# Comparative Genomics of the Core Type III Secretion System Locus, Extended T3SS Region, and Pathogenicity Islands in Enteropathogenic *Providencia alcalifaciens* and *P. rustigianii*

**DOI:** 10.64898/2026.12.15.774413

**Authors:** M. John Albert, Dieter Bulach

## Abstract

Certain strains of *Providencia alcalifaciens* and *P. rustigianii* cause diarrhea (hence Enteropathogenic) using a plasmid-encoded type III secretion system (T3SS) whose organization and variation across strains remain poorly defined. We analyzed 12 Enteropathogenic Providencia plasmid sequences (11 *P. alcalifaciens* and one *P. rustigianii* JH-1) via BLASTn, coordinate mapping, GC composition analysis (with EMBOSS and significance with Friedman and Holm-adjusted Wilcoxon tests), maximum-likelihood T3SS core phylogeny using MAFFT and IQ-TREE, and plasmid analysis using PlasmidFinder, and NCBI CD-Search. Across all isolates, the core T3SS locus (30,711–31,509 bp) maintained a conserved *Salmonella* pathogenicity island 1 (SPI-1)-like gene order, while extended T3SS regions (50,871–69,506 bp) harbored 10 virulence determinants with nine profiles. Suggestive pathogenicity islands (PAIs, 59,628–119,626 bp) were bordered by mobile genetic elements and showed lower GC content (median 37.5%) than whole plasmids (median 39.0%, Holm-adjusted P = 0.0045) and host chromosomes (median 42.0%, Holm-adjusted P = 0.0030), within an overall significant GC difference across compartments (Friedman P = 1.36 × 10⁻⁶). PlasmidFinder found no hits, whereas CD-Search identified a conserved RepA_IncFII_LM replication domain. These features define a plasmid-borne PAI with variable boundaries rather than a fixed chromosomal attachment site. Core T3SS phylogeny resolved two supported lineages (UFBoot = 100%) with *P. rustigianii* JH-1 nested within a *P. alcalifaciens* clade, indicating interspecies plasmid exchange. Given its in vitro conjugative transferability, applying the “Enteropathogenic” pathotype label across *Providencia* and related Morganellaceae acquiring this *Providencia* virulence plasmid is warranted.

**IMPORTANCE:** Diarrhea caused by *Providencia alcalifaciens* and *P. rustigianii* depends on a plasmid-encoded type III secretion system (T3SS), yet the organization and strain-to-strain variation of this virulence region remain poorly defined. Comparing 12 Enteropathogenic *Providencia* plasmids revealed a conserved *Salmonella* SPI-1-like core embedded within a variable, AT-rich region bounded by mobile elements—a profile characteristic of a plasmid-borne pathogenicity island (PAI) rather than a chromosome-borne PAI anchored at fixed attachment sites. Conserved domain searches also identified an IncFII-like replication domain (RepA_IncFII_LM) missed by standard PlasmidFinder screening. Because the *P. rustigianii* plasmid transfers by *in vitro* conjugation, applying the “Enteropathogenic” pathotype label to *Providencia* and related human-associated Morganellaceae carrying this plasmid provides a clearer classification framework. Recognizing Enteropathogenic *Providencia* spp. as diarrheal pathogens will help address unexplained diarrheal illness.

## INTRODUCTION

The genus *Providencia*, belonging to the family Morganellaceae within the order Enterobacterales, contains diverse bacterial species that are widely distributed in the environment and commonly found in soil, water, sewage, and insects [1–4]. In addition to these environmental reservoirs, *Providencia* species, particularly *Providencia alcalifaciens* and *P. rustigianii*, are recognized members of the normal intestinal flora of humans [5,6] and various animals [7]. While predominantly behaving as benign commensals within the gastrointestinal tract, these organisms possess significant opportunistic pathogenic potential. When isolated from sites outside the digestive tract, they are known to cause a spectrum of clinical diseases in humans, including severe urinary tract infections, nosocomial bacteraemia, burns, and wound infections [8].

For a long period, clinical observations and epidemiological data suggested that certain strains of *Providencia* might also function as primary diarrheagenic pathogens [9,10]. However, a definitive causal link remained elusive until a breakthrough by Albert et al [11], who demonstrated that *P. alcalifaciens*-induced diarrhea is driven by an active cellular invasion mechanism. Following this discovery, the global public health significance of *P. alcalifaciens* as an enteric pathogen became increasingly evident through outbreaks of acute diarrhea. These included a massive foodborne gastroenteritis outbreak in school children in Fukui, Japan [12], as well as a nation-wide outbreak of fatal hemorrhagic diarrhea among dog populations in Norway [13]. It was also shown to be associated with endemic diarrhea in children through a case-control study in Bangladesh [14].

More recently, a pivotal genomic milestone was achieved when Bulach et al [15] demonstrated that this invasive phenotype, and by extension the diarrheagenic capacity of the bacteria, is mediated by a Type III Secretion System (T3SS) machinery encoded on a large virulence plasmid (∼162 kb). This lineage includes the landmark *P. alcalifaciens* strain 2939/90, another diarrheagenic isolate, 205/92 isolated from a diarrheal case in Bangladesh [16,17], clonal Fukui outbreak isolates from Japan characterized in recent sequencing efforts [18], and canine hemorrhagic outbreak strains from Norway [19]. Bulach et al [15] recommended that the term “Enteropathogenic” should be applied to strains that carry the virulence plasmid to distinguish them from commensal strains. Despite the profound clinical implications of the pathogenic attribute of diarrheagenic strains, there is currently very little comparative information available regarding the structural organization, sequence conservation, and evolutionary origins of the T3SS locus and its associated flanking regions in *P. alcalifaciens* and *P. rustigianii*. To address this critical knowledge gap, the present study utilized a comparative genomic analysis to systematically characterize the plasmid-borne T3SS architectures across 12 distinct Enteropathogenic *Providencia* clinical isolates.

## MATERIALS AND METHODS

### Bacterial strains and genomic data retrieval

A total of 12 Enteropathogenic *Providencia* plasmid reference sequences were evaluated in this study, comprising 11 *P. alcalifaciens* strains and one *P. rustigianii* strain (JH-1) (Table 1). To identify isolates possessing the T3SS locus plasmid, the complete nucleotide sequence of the large virulence plasmid from *P. alcalifaciens* strain 205/92 (GenBank accession no. CP151777.1) was utilized as a molecular query and blasted against the National Center for Biotechnology Information (NCBI) database using the Basic Local Alignment Search Tool (BLASTn). This BLAST search identified 11 *P. alcalifaciens* isolates and one *P. rustigianii* isolate matching the query sequence, returning a query coverage range of 57% to 100% and a nucleotide sequence identity range of 97% to 100% (Table S1).

**Table 1.** Flanking structures of pathogenicity islands (PAIs) of *Providencia* strains.

| **Strain identity\*** | **Accession no.** | **Structure after the left end of PAI** | **Structure after the right end of PAI** |
|---|---|---|---|
| 2939/90 | NZ_CP116944.1 | AAA family ATPase | Hypothetical protein |
| 205/92 | CP151777.1 | Hypothetical protein | Fic family protein |
| RIMD1656011 | NZ_AP051992.1 | DUF8038 domain-containing protein | Fic/DOC family protein |
| RIMD1656030 | NZ_AP051995.1 | DUF8038 domain-containing protein | Fic/DOC family protein |
| 2019-04-29292-1-3 | NZ_OU659163.1 | Hypothetical protein | DUF3491 domain-containing protein |
| 2019-04-28369-1-2 | NZ_OU659121.1 | DUF3491 domain-containing protein | Helix-turn-helix domain-containing protein |
| 2019-04-29034-1-3 | NZ_OU659126.1 | DUF3491 domain-containing protein | Hypothetical protein |
| 2019-04-27799-1-2 | NZ_OU659114.1 | DUF3491 domain-containing protein | Hypothetical protein |
| 2019-04-28370-1-5 | NZ_OU659132.1 | DUF3491 domain-containing protein | Hypothetical protein |
| 2019-01-3283-1-1 | NZ_OU659119.1 | IS3 family transposase | DUF3491 domain-containing protein |
| 2019-04-29290-1-7 | NZ_OU659151.1 | Hypothetical protein | Substrate-binding domain-containing protein |
| *P. rustigianii* JH-1 | NZ_AP018947.1 | Lysis system i-spanin subunit Rz | RepA family replication protein |

\*Unless otherwise indicated, strains belong to *Providencia alcalifaciens*.

### The core T3SS locus delineation in the plasmid

Restricted strictly to the internal structural injection machinery extending from the first conserved regulator locus (*orgA/mxiK*) forward to the outer membrane ring component (*sctC*), spanning a sequence region of 30,711 bp to 31,509 bp (Table S2).

### The extended T3SS locus delineation in the plasmid

Mapped to encompass the core T3SS cluster (SctK-SctC) together with its flanking upstream and downstream regions encoding effector-specific chaperones (such as SicP) and secreted T3SS effectors/virulence determinants—including an EspG-domain-containing protein (EspG), BopA (Burkholderia outer protein A), a WxxxE-family effector (WxxxE), cycle-inhibiting factor (CIF), an ADP-ribosyltransferase (ADPRT), an OspG-family effector kinase (OspG), a protein tyrosine phosphatase (PTP), a YopJ/AvrA-family T3SS effector serine/threonine acetyltransferase (AT), an NEL-type E3 ubiquitin ligase (NEL-E3), and a TcdA/TcdB catalytic glycosyltransferase toxin (TcdA/TcdB), spanning ∼50.9–69.5 kb (Table S3).

### The T3SS-associated virulence region (pathogenicity island) in the plasmid

Defined comprehensively as the pathogenicity island (PAI), spanning the entire horizontally acquired block bounded by the outermost flanking insertion sequences (IS), transposable elements, or integrase genes (59.6–119.6 kb) (Table S1).

### Calculation of GC composition

The GC content of the parent bacterium and the plasmid containing the T3SS locus was read from the NCBI annotation site. The GC content of the PAI and the plasmid devoid of the PAI were determined online by analyzing the extracted FASTA sequences using the geecee tool (https://www.bioinformatics.nl/cgi-bin/emboss/geecee) (Table 2).

**Table 2.** GC content (%) of bacterial chromosome and different plasmid segments.

| **Isolate identity\*** | **NCBI accession** | **Host chromosome** | **Full plasmid** | **PAI** | **Plasmid without PAI** |
|---|---|---|---|---|---|
| 2939/90 | NZ_CP116944.1 | 41.5 | 39.0 | 37.0 | 41.0 |
| 205/92 | CP151777.1 | 42.0 | 38.5 | 37.0 | 41.0 |
| RIMD1656011 | NZ_AP051992.1 | 42.0 | 39.0 | 36.0 | 41.0 |
| RIMD1656030 | NZ_AP051995.1 | 42.0 | 39.0 | 36.0 | 36.0 |
| 2019-04-29292-1-3 | NZ_OU659163.1 | 42.0 | 39.0 | 38.0 | 40.0 |
| 2019-04-28369-1-2 | NZ_OU659121.1 | 42.0 | 39.0 | 38.0 | 40.0 |
| 2019-04-29034-1-3 | NZ_OU659126.1 | 42.0 | 39.0 | 38.0 | 40.0 |
| 2019-04-27799-1-2 | NZ_OU659114.1 | 42.0 | 39.0 | 38.0 | 40.0 |
| 2019-04-28370-1-5 | NZ_OU659132.1 | 42.0 | 39.0 | 38.0 | 40.0 |
| 2019-01-3283-1-1 | NZ_OU659119.1 | 42.0 | 37.5 | 37.0 | 39.0 |
| 2019-04-29290-1-7 | NZ_OU659151.1 | 42.0 | 37.5 | 38.0 | 35.0 |
| *P. rustigianii* JH-1 | NZ_AP018947.1 | 41.0 | 38.5 | 36.0 | 40.0 |

*Footnote:* \*Unless otherwise indicated, the isolates are *P. alcalifaciens*. PAI, pathogenicity island. Summary values (median, IQR, range) across the 12 isolates: host bacterial chromosome, 42.0% (0.0%, 41.0–42.0%); full plasmid, 39.0% (0.5%, 37.5–39.0%); PAI, 37.5% (1.25%, 36.0–38.0%); and plasmid without PAI, 40.0% (0.5%, 35.0–41.0%). GC content differed significantly among the four genomic compartments (Friedman test, χ<sup>2</sup> = 30.03, *P* = 1.36 × 10<sup>−6</sup>). Pairwise comparisons (two-sided Wilcoxon signed-rank test, Holm-adjusted *P* values): host chromosome vs. full plasmid, *P* = 0.0030; host chromosome vs. PAI, *P* = 0.0030; host chromosome vs. plasmid without PAI, *P* = 0.0030; full plasmid vs. PAI, *P* = 0.0045; PAI vs. plasmid without PAI, *P* = 0.0368; and full plasmid vs. plasmid without PAI, *P* = 0.2036 (not significant).

### Maximum-likelihood phylogenetic reconstruction

Phylogenetic relationships among the T3SS loci were reconstructed using the extracted ∼31 kb core structural sequences from all 12 isolates. Raw multi-FASTA files were standardized using the FASTA Width Formatter on the public Galaxy server [20]. Multiple sequence alignments were executed using MAFFT v7.453 under the automated heuristic selection parameter (mafft --auto) to optimize position-scoring matrices across all aligned positions [21]. A maximum-likelihood (ML) evolutionary tree was constructed using IQ-TREE v2.1.2 [22]. Automated model testing via ModelFinder identified the General Time Reversible model with empirical base frequencies and a four-category gamma rate variation among sites (GTR+F+G4) as the best-fit substitution framework based on the Bayesian Information Criterion [23]. Branch node split support was calculated simultaneously using 1,000 Ultrafast Bootstrap (UFBoot) iterations [24]. The resulting phylogenetic tree was mid-point rooted and formatted in IcyTree [25].

### Incompatibility screening and replicon domain profiling

Plasmid sequences were screened for incompatibility groups using PlasmidFinder under default settings (*Enterobacteriaceae* database; 95% minimum nucleotide identity and 60% minimum coverage). To map replication initiation modules, the accession number of each plasmid was submitted to the NCBI Batch CD-Search Portal to perform a reverse position-specific BLAST against the Conserved Domain Database (CDD) [26]. Domain classifications were restricted strictly to verified hits matching the established profile model (RepA_IncFII_LM) for the replication domain core at a high statistical confidence threshold (E-value < 10^−6^).

### Statistical methods

Because GC% values were not normally distributed with skewed outliers and a small sample size (*n* = 12 matched isolates), data were summarized as medians, interquartile ranges (IQRs), and ranges (minimum–maximum). Overall differences in GC% across the four matched genomic compartments within the same isolates were evaluated using the non-parametric Friedman test, followed by two-sided Wilcoxon signed-rank tests for pairwise comparisons with Holm adjustment for multiple testing (*m* = 6 comparisons). A two-sided *P ≤* 0.05 (Holm-adjusted *P ≤* 0.05 for pairwise comparisons) was considered statistically significant.

## RESULTS

### Boundaries of various plasmid regions

Across the 12 *Providencia* plasmids analyzed (11 *P. alcalifaciens* and 1 *P. rustigianii* isolate), total plasmid sizes ranged from 127,696 bp (NZ_CP116944.1) to 171,426 bp (NZ_OU659126.1 and NZ_OU659132.1), with a mean of 160,613 ± 16,271 bp. The core T3SS locus was tightly conserved in length across all 12 isolates (30,711–31,509 bp; mean 31,240 ± 287 bp), whereas the extended T3SS region spanned 50,871–69,506 bp (mean 56,838 ± 5,648 bp). Full pathogenicity islands (PAIs) ranged from 59,628 bp (NZ_OU659119.1) to 119,626 bp (NZ_OU659151.1; mean 78,521 ± 15,549 bp), accounting for 35.29%–77.69% of total plasmid length (mean 49.25%) and leaving 34,361–109,344 bp (mean 82,092 ± 20,831 bp) of non-PAI plasmid sequence. Circular origin wrapping occurred in core, extended, or PAI coordinates in four plasmids (NZ_CP116944.1, NZ_AP051992.1, NZ_AP051995.1, and NZ_OU659163.1), and PAI flanks were consistently bounded by mobile-element or recombination-related features, including transposases, integrases, and recombinases. Complete coordinate mappings, lengths, and boundary annotations for each isolate are detailed in Table S1.

Comparison of the genomic regions flanking the pathogenicity islands (PAIs) across the 12 *Providencia* isolates showed no conserved attachment site or uniform pair of boundary proteins across the dataset (Table 1). Instead, PAIs were flanked by diverse functional and uncharacterized proteins, including AAA family ATPase, Fic and Fic/DOC family proteins, helix-turn-helix and substrate-binding domain proteins, IS3 family transposase, lysis system i-spanin subunit Rz, RepA family replication protein, and hypothetical proteins. Identical flanking pairs were restricted to small subsets—DUF8038 domain-containing protein and Fic/DOC family protein in strains RIMD1656011 and RIMD1656030, and DUF3491 domain-containing protein and a hypothetical protein in strains 2019-04-29034-1-3, 2019-04-27799-1-2, and 2019-04-28370-1-5. A DUF3491 domain-containing protein appeared most frequently (6/12 strains), occurring at either the left or right boundary.

### Conservation of the core T3SS architecture

Comparative genomic analysis across the Type III Secretion System (T3SS) locus of 11 *P. alcalifaciens* isolates and one *P. rustigianii* isolate (JH-1) with gene products including hypothetical proteins (HPs), strand orientation (+/−), and consecutive repeats are shown in Table S2. Across all 12 isolates, the standardized locus products followed an identical syntenic arrangement: SctK–SctJ–SctI–SctF–SctD–IagB–HilA/EilA–IacP–SctA–SctB–SctE– SicA–SctU–SctT–SctS–SctR–SctQ–SctP–SctO–SctN–SpaK–SctV–SctW–SctC. Minor strain-specific variations were restricted to an additional HP at position 12 and a tandem SctP duplication at positions 22–23 in *P. alcalifaciens* 2939/90, and an additional HP at position 21 in *P. alcalifaciens* RIMD1656011, which shifted their downstream loci relative to the remaining isolates. Functionally, the components were arranged as: outer membrane secretin (SctC), inner membrane rings (SctD, SctJ), inner rod (SctI), export apparatus (SctR, SctS, SctT, SctU, SctV), ATPase (SctN), cytoplasmic/sorting complex (SctK, SctO, SctQ), needle (SctF), needle length control (SctP), needle tip (SctA), translocon pore (SctB, SctE), transcriptional regulator (HilA/EilA), chaperones (SicA, SpaK), export gatekeeper factor (SctW), and invasion-associated accessory proteins (IagB, IacP) [27]. The core region ranged from 30.7 to 31.5 kb in length.

### Virulence determinants and flanking boundary elements of the extended T3SS region

Flanking virulence determinants across the extended T3SS region of the 12 *Providencia* plasmids comprised 10 virulence-associated determinants (CIF, WxxxE, BopA, EspG, OspG, NEL-E3, ADPRT, PTP, TcdA/TcdB, and AT) arranged into nine distinct profiles (Table S3). One six-determinant profile (CIF, WxxxE, BopA, EspG, PTP, NEL-E3) was shared across three *P. alcalifaciens* isolates (2019-04-29292-1-3, 2019-04-28369-1-2, and 2019-04-29034-1-3), and a five-determinant profile (WxxxE, BopA, EspG, PTP, NEL-E3) was shared across two isolates (2019-04-27799-1-2 and 2019-04-28370-1-5). Each of the remaining seven isolates carried a unique determinant repertoire: seven determinants in RIMD1656011 (CIF, WxxxE, BopA, EspG, TcdA/TcdB, ADPRT, OspG), six in 2939/90 (CIF, WxxxE, BopA, EspG, OspG, ADPRT), four in 205/92 (BopA, EspG, ADPRT, TcdA/TcdB), three each in RIMD1656030 (CIF, OspG, ADPRT), 2019-01-3283-1-1 (OspG, CIF, AT), and 2019-04-29290-1-7 (NEL-E3, OspG, CIF), and two in *P. rustigianii* JH-1 (CIF, OspG). Across all 12 isolates, CIF was the most frequent determinant (9/12, 75.0%), followed by BopA and EspG (8/12 each, 66.7%), WxxxE (7/12, 58.3%), OspG and NEL-E3 (6/12 each, 50.0%), PTP (5/12, 41.7%), ADPRT (4/12, 33.3%), TcdA/TcdB (2/12, 16.7%), and AT (1/12, 8.3%).

The flanking margins of the extended T3SS region were predominantly associated with mobile genetic elements, replication genes, or secretion-related loci, forming eight distinct left–right boundary pairs across the 12 plasmids (Table S3). On the left boundary, transposases and integrases accounted for 10 of the 12 isolates (83.3%)—comprising IS3 family transposase in five isolates (2019-04-28369-1-2, 2019-04-29034-1-3, 2019-04-27799-1-2, 2019-04-28370-1-5, and 2019-01-3283-1-1), transposase family protein in two (RIMD1656011 and RIMD1656030), and single occurrences of IS1 family transposase (2939/90), IS481 family transposase (*P. rustigianii* JH-1), and integrase core domain-containing protein (2019-04-29290-1-7)—alongside type II secretion system pilot lipoprotein GspS (2019-04-29292-1-3) and hypothetical protein (205/92). On the right boundary, four *P. alcalifaciens* plasmids (2939/90, 205/92, RIMD1656011, and RIMD1656030) ended at a RepA family replication protein, and four isolates (2019-04-28369-1-2, 2019-04-29034-1-3, 2019-04-27799-1-2, and 2019-04-28370-1-5) shared a type II secretion system pilot lipoprotein GspS right boundary. The remaining four isolates had distinct right boundaries: DUF3491 domain-containing protein (2019-04-29292-1-3), IS3 family transposase (2019-01-3283-1-1), transposase (2019-04-29290-1-7), and integrase core domain-containing protein (*P. rustigianii* JH-1).

### Plasmid incompatibility screening and conserved replication domain profiling

Nucleotide-based incompatibility screening of the 12 *Providencia* plasmid sequences using PlasmidFinder under default parameters yielded no hits matching the threshold. In contrast, conserved domain profiling via NCBI Batch CD-Search identified a conserved RepA_IncFII_LM replication initiation domain (E-value < 10^−6^) across the plasmids.

### GC% profiling of bacterial chromosome and plasmid regions

Across the 12 isolates, GC content differed significantly among the four genomic compartments (Table 2; Friedman test, *χ*^2^ = 30.03, *P* = 1.36 × 10^−6^). For the host bacterial chromosome, GC content had a median of 42.0% (IQR 0.0%, range 41.0–42.0%), with 10 of the 12 isolates at 42.0%, isolate 2939/90 at 41.5%, and isolate JH-1 at 41.0%. The full plasmid exhibited a median GC content of 39.0% (IQR 0.5%, range 37.5–39.0%), which was significantly lower than that of the host bacterial chromosome (Wilcoxon signed-rank test, *P* = 0.0030). The pathogenicity island (PAI) had a median GC content of 37.5% (IQR 1.25%, range 36.0–38.0%), which was significantly lower than both the host chromosome (*P* = 0.0030) and the intact full plasmid (*P* = 0.0045). For the plasmid without PAI, GC content had a median of 40.0% (IQR 0.5%, range 35.0–41.0%). Although this PAI-depleted plasmid backbone remained significantly lower in GC content than the host chromosome (*P* = 0.0030), it was significantly higher in GC content than the PAI itself (*P* = 0.0368). The overall difference in GC content between the plasmid without PAI and the intact full plasmid did not reach statistical significance (*P* = 0.2036), reflecting two divergent outlier isolates—RIMD1656030 at 36.0% and 2019-04-29290-1-7 at 35.0%—that contrasted with the remaining 10 isolates (39.0–41.0%).

### Phylogenetic relationships among core T3SS loci

Maximum-likelihood phylogenetic reconstruction of the aligned ∼31 kb core T3SS locus (GTR+F+G4 model) resolved the 12 *Providencia* isolates into strongly supported primary lineages (UFBoot = 100%; Figure 1), separated by short internal branch lengths (∼0.01-0.02 nucleotide substitutions per site). The first major clade (UFBoot = 100%) grouped four human-associated *P. alcalifaciens* isolates: strains 2939/90 (NZ_CP116944.1) and 205/92 (CP151777.1), which diverged basally with near-zero terminal branch lengths, and a strongly supported sister pair (UFBoot = 100%) comprising the Japanese foodborne outbreak isolates, RIMD1656030 (NZ_AP051995.1) and RIMD1656011 (NZ_AP051992.1). The second major clade (UFBoot = 100%) placed the canine *P. alcalifaciens* isolate 2019-04-29290-1-7 (NZ_OU659151.1) on a distinct basal branch, followed sequentially by *P. rustigianii* JH-1 (NZ_AP018947.1; node UFBoot = 100%) and canine *P. alcalifaciens* isolate 2019-01-3283-1-1 (NZ_OU659119.1; node UFBoot = 99%). The remaining five canine *P. alcalifaciens* isolates from 2019 (2019-04-28369-1-2, 2019-04-29292-1-3, 2019-04-29034-1-3, 2019-04-28370-1-5, and 2019-04-27799-1-2) formed a tightly clustered terminal group with negligible branch length divergence and moderate-to-high internal bootstrap support (UFBoot = 63%-100%).

**Figure 1.**
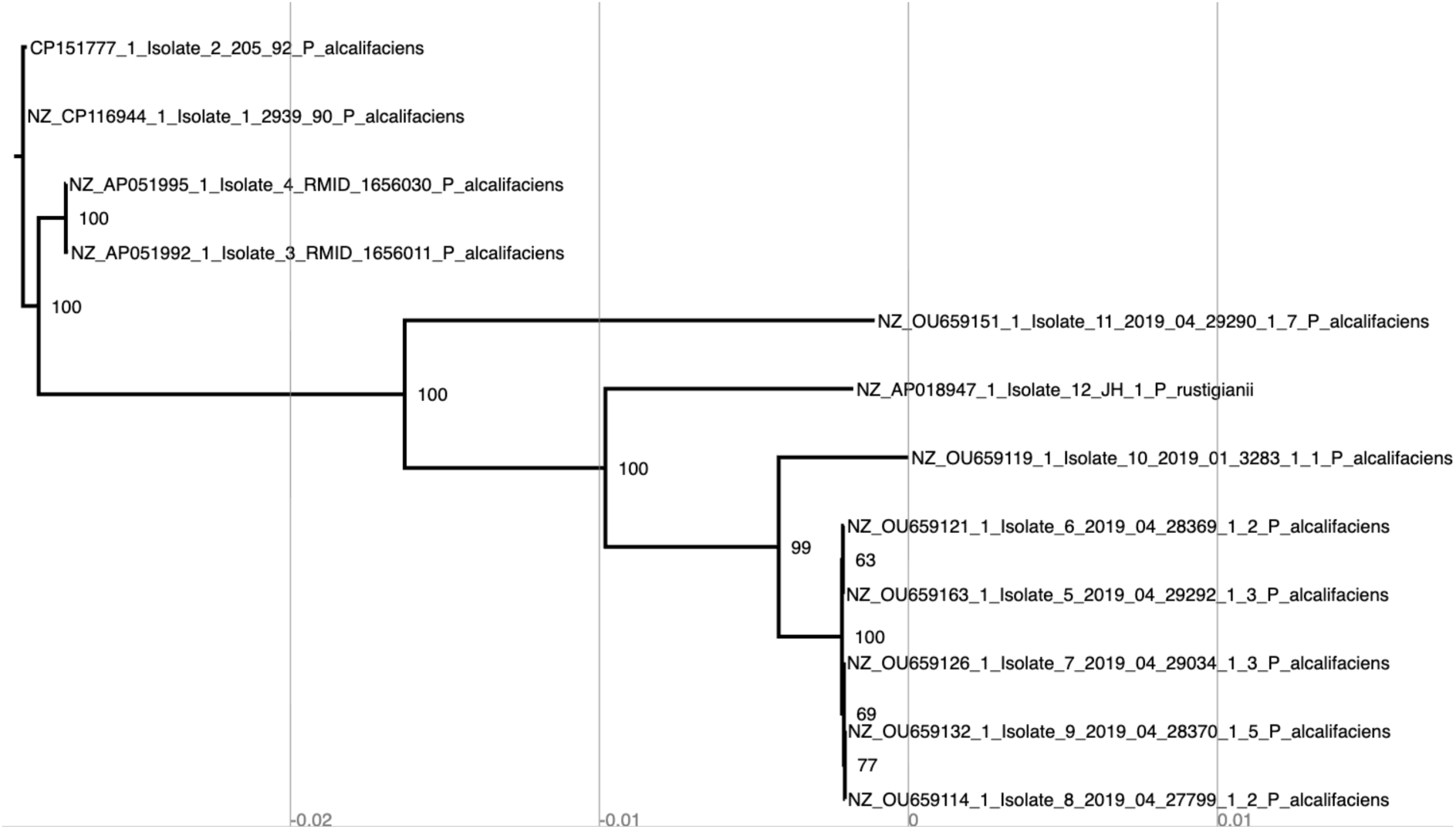
Mid-point rooted maximum-likelihood phylogenetic tree of the core T3SS locus across the 12 Enteropathogenic *Providencia* isolates. The tree was reconstructed in IQ-TREE v2.1.2 from a MAFFT alignment of the conserved ∼31 kb core T3SS locus under the best-fit GTR+F+G4 substitution model, with branch support values from 1,000 Ultrafast Bootstrap (UFBoot) replicates shown at nodes. Tips are labeled by accession, isolate number, strain identifier, and species (*P. alcalifaciens* or *P. rustigianii*), and horizontal intervals along the bottom axis represent 0.01 nucleotide substitutions per site.

## DISCUSSION

The structural, comparative, and phylogenetic characterisation carried out across these 12 *Providencia* study isolates provided definitive molecular evidence identifying a highly conserved core T3SS embedded within a variable, plasmid-borne PAI architecture. Our primary research focus was centred on *P. alcalifaciens*; however, a notable limitation during the initiation of this study was the lack of available sequenced isolates of random origin from diverse ecological or geographical sources within NCBI repository. Soon after the initial verification that a plasmid-mediated T3SS drives diarrhea in *P. alcalifaciens* [15], sequencing studies reported a remarkably similar plasmid-borne mechanism of invasiveness and diarrheagenicity in *P. rustigianii* [28]. Moreover, their functional assays demonstrated that this T3SS-bearing virulence plasmid could be transferred to other enteric bacteria via conjugation, and that targeted mutation of genes within the plasmid T3SS locus successfully abrogated cellular invasion and diarrheagenicity. Therefore, *P. rustigianii* strain JH-1 was included to provide interspecies comparison data.

Multiple lines of bioinformatic evidence demonstrated that the T3SS machinery exhibits a high structural and organizational similarity to the ancestral SPI-1 (*Salmonella* Pathogenicity Island-1) molecular subfamily, rather than the *Yersinia* Ysc, *Chlamydia*, or flagellar secretory subfamilies [29]. At the sequence level, T3SS in JH-1 exhibits striking structural and functional alignment with the *Salmonella* SPI-1 model [28]. This similarity is further supported by our findings across the *P. alcalifaciens* isolates and subsequently in the sequencing studies of the clonal Fukui outbreak strains [18]; in the Fukui outbreak strains, 18 structural genes of the plasmid-encoded T3SS were almost identical to those of the *Salmonella* SPI-1. First, the core apparatus maintains an invariant sequence block of between 30.7 kb and 31.5 kb, which closely mirrors the ∼31–32 kb region characteristic of the SPI-1 system. Second, the structural core genes are 100% complete and share an identical linear operon topography. The plasmid-associated T3SS loci examined in *P. alcalifaciens* and *P. rustigianii* belong to the Inv/Mxi-Spa family of injectisomes [30], sharing structural organization and sequence homology with the SPI-1 T3SS [17,29]. This link was further strengthened by the functional experiments of Klein et al [31] who used an internal target sequence such as *sicA* from the *Providencia* strain 205/92 to successfully substitute the corresponding gene in *Salmonella.* It should be remembered that this plasmid-mediated Inv-Mxi-Spa family T3SS is completely distinct from, and unrelated to, the endogenous chromosomal T3SS locus that is universally carried across all *P. alcalifaciens* genomes [15].

Across all 12 isolates, both the intact plasmid (median 39.0%, range 37.5–39.0%) and the pathogenicity island (PAI; median 37.5%, range 36.0–38.0%) exhibited significantly lower GC contents than the host bacterial chromosome (median 42.0%, range 41.0–42.0%; *P* = 0.0030 for both comparisons). An atypical, AT-rich base composition in plasmids and pathogenicity islands relative to the core chromosome is a well-established signature of horizontal gene transfer, reflecting foreign DNA acquired from distinct donor backgrounds that has not yet undergone full mutational amelioration toward the host chromosomal GC equilibrium [32–34]. Furthermore, the observation that the PAI was significantly more AT-rich than the intact plasmid (*P* = 0.0045) supports the view that the virulence island represents a distinct, laterally acquired genetic module integrated into the plasmid [33,35].

When the PAI sequence was excluded, the remaining plasmid backbone (plasmid without PAI) displayed a median GC content of 40.0% (IQR 0.5%), which was significantly higher than that of the PAI itself (*P* = 0.0368) and shifted closer to the host chromosomal baseline (42.0%) in 10 of the 12 isolates (39.0–41.0%). This upward shift indicates that the AT-rich PAI depresses the overall GC% of the composite plasmid in most strains, whereas the core plasmid backbone has experienced longer co-evolutionary residence with the host or originated from a genomic background closer in nucleotide composition to the host chromosome [32,36].

Despite this general trend, the overall pairwise difference between the intact plasmid and the PAI-depleted plasmid backbone did not reach statistical significance (*P* = 0.2036), largely owing to two notable outlier isolates: RIMD1656030 (36.0% without PAI vs. 39.0% full plasmid) and 2019-04-29290-1-7 (35.0% without PAI vs. 37.5% full plasmid and 38.0% PAI). Rather than contradicting the horizontal acquisition model, these strain-specific deviations point to structural or compositional heterogeneity within the non-PAI regions of those two plasmids—such as variation in the length of the flanking regions, acquisition of additional AT-rich mobile genetic elements (e.g., insertion sequences or transposons), or mosaic recombination events outside the PAI [34,36].

The structural characterization of the PAI boundaries provides important insights into how this virulence region is captured and maintained within Enteropathogenic *Providencia* species. Unlike classic chromosomal pathogenicity islands—such as the Locus of Enterocyte Effacement (LEE) in Enteropathogenic *Escherichia coli* or the SPI-1 cassette in *Salmonella*—the *Providencia* T3SS platform completely bypasses rigid, fixed chromosomal integration sites. In those traditional chromosomal models, integration is strictly anchored into highly conserved, site-specific landmarks like tRNA loci (*pheU* or *selC*) [37] and relies on nearby core housekeeping genes (*fhlA* and *mutS*) [38] to anchor their positions. This chromosomal anchor provides a long-term evolutionary stability to the PAI.

The Enteropathogenic *Providencia* strains, by contrast, do not rely on fixed chromosomal target sites, instead carrying their PAIs on large, autonomous IncFII-family plasmid backbones unified by a conserved RepA_IncFII_LM-like replication domain across all 12 plasmids. Within these plasmids, the absence of a single, conserved flanking gene pair— and the presence of diverse insertion, transposase, and recombination elements at PAI borders—indicates that PAI acquisition was not restricted to a single ancestral insertion event, but rather reflects multiple independent horizontal acquisitions and subsequent local rearrangements. Specifically, shared flanking pairs among closely related subsets point to clonal dissemination following integration, whereas the IS3 family transposase in strain 2019-01-3283-1-1, phage- and plasmid-associated features (i-spanin subunit Rz and RepA) in *P. rustigianii* JH-1, and variable DUF3491 orientation across the 2019-04 isolates illustrate ongoing modular remodeling. Freed from the spatial constraints of a fixed chromosomal locus, this plasmid platform accommodates variable accessory gene content and fluid PAI size boundaries. Consistent with our finding of varying GC content, the genomic characterization by Hassan et al [18] similarly demonstrated a tightly conserved T3SS structural core paired with pronounced structural diversification across the broader flanking boundaries, showing that Fukui outbreak isolates uniquely harbor an intact prophage region whereas geographically diverse strains from separate outbreaks vary in accessory toxins and alternative secretion systems.

In the mid-point rooted maximum-likelihood phylogeny of the ∼31 kb core T3SS locus (Figure 1), the 12 isolates partitioned into two strongly supported clades (UFBoot = 100%) yet maintained a remarkably high 96.7% to 99.9% sequence identity baseline across all aligned positions. This narrow margin of divergence (less than 3.3%) demonstrated strong evolutionary conservation across the core T3SS loci represented in the tree. Notably, *P. rustigianii* JH-1 nested within the second clade alongside *P. alcalifaciens* isolates from 2019 rather than forming a deep, distant outgroup, providing direct phylogenetic evidence of recent interspecies conjugative transfer of the virulence plasmid between *P. alcalifaciens* and *P. rustigianii.* When evaluating the tight terminal clustering within each clade, it is important to recognize that two human isolates originated from a clonal foodborne outbreak in Fukui, Japan [18], while seven canine isolates were from an acute haemorrhagic diarrhea outbreak tracked in concurrent national surveillance [19]. Because this cohort is heavily shaped by clustered epidemiological events, these closely related clades represent highly clonal lineages rather than independent macro-evolutionary milestones.

While the extrachromosomal T3SS locus identified across Enteropathogenic *Providencia* lineages has previously been characterized simply as a mobile gene cluster or a specialized pathotype region, its collective genomic features dictated that it is most accurately classified as a true plasmid-borne PAI. Classical paradigms require a PAI to be a distinct, horizontally acquired genetic block restricted to pathogenic variants, carrying complex virulence systems, displaying anomalous base composition, and bounded by mobile structural remnants [39,40]. Our data robustly satisfied every pillar of this paradigm, adapting these features to an entirely extrachromosomal architecture across four distinct criteria: A **distinct compositional asymmetry –** the statistically significant inward drop in GC content relative to both the plasmid backbone and host chromosome provided unmistakable molecular evidence of an ancient HGT event from a foreign low-GC donor genus before vertical mutation pressures could ameliorate the unique signature [32]. **Flanking mobile elements –** diverse insertion and recombinational elements bracketing the island margins served as a blueprint of past transposition or recombination events that successfully captured the core T3SS into the autonomous vector. This mobile architecture mirrored the structural layout of the *Shigella flexneri* pWR100 virulence plasmid, where extensive insertion networks drive the plasticity of adjacent effector genes while safeguarding the integrity of the core entry syringe [41,42]. **Functional autonomy -** biological validation confirmed that this self-contained, mobile module is directly responsible for fundamentally shifting the clinical outcome. Isogenic deletions of core structural genes (Δ*pspaL* in strain JH-1 and Δ*invA₁ₐ* in outbreak strain RIMD1656030) caused a complete loss of epithelial cell invasion (HeLa and Caco-2, respectively) and totally abrogated enterotoxic fluid accumulation and pathological mucosal lesions in rabbit models [18,28]. Furthermore, horizontal transfer of these intact plasmid vectors to recipient bacteria via in vitro conjugation yielded full cellular invasiveness and enterotoxicity to the transconjugants, proving its autonomous virulence potential. **Fluid boundary plasticity –** bypassing fixed chromosomal tRNA integration anchors [37,43] in favor of an autonomous IncFII plasmid backbone mirrored the evolutionary strategy of the *Yersinia enterocolitica* pYV / pCD1 virulence plasmid family, where the inheritance of critical pathogenesis machinery is tightly coordinated with the host’s autonomous extrachromosomal backbone [44], allowing the island to maintain highly fluid boundaries (59.6-119.6 kb spans) to continuously alter its accessory effector footprint (CIF, WxxxE, BopA, EspG, OspG, NEL-E3, ADPRT, PTP, TcdA/TcdB, and AT) without disrupting the host’s core housekeeping genome.

Although nucleotide-level screening with PlasmidFinder failed to assign an incompatibility group under standard thresholds, protein-level conserved domain profiling consistently detected the RepA_IncFII_LM replication core. This discrepancy reflects substantial nucleotide sequence divergence within *Providencia* replication loci relative to canonical *Enterobacteriaceae* reference alleles in PlasmidFinder, despite conservation of the underlying IncFII replication domain architecture. Consequently, relying solely on standard nucleotide replicon databases may under-detect or misclassify IncFII-like virulence plasmids in *Providencia*, whereas domain-level profiling provides a more sensitive approach for resolving their plasmid backbone lineage.

As indicated earlier, in vitro studies indicated that the T3SS plasmid of *P. rustigianii* JH-1 could be transferred to both related and unrelated bacteria by conjugation [28]. This portends the possibility of transfer of this plasmid to other bacteria in nature such as commensal bacteria. Based on the strict requirement of this plasmid-mediated machinery for disease manifestation, we recommend that the “Enteropathogenic” pathotype prefix be universally applied across the genus *Providencia* and systematically extended to other genera associated with humans within the Morganellaceae, such as *Proteus* and *Morganella*, should they acquire this mobile virulence plasmid vector.

## Supporting information

Prov_T3SS_TableS1

Prov_T3SS_TableS2

Prov_T3SS_TableS3

## SUPPLEMENTARY MATERIAL

Table S1: Coordinate mapping of T3SS region and adjacent regions across the 12 *Providencia* isolates.

Table S2: Gene/protein order and standardized nomenclatures across the T3SS locus of *P. alcalifaciens* (isolates 1-11) and *P. rustigianii* (isolate 12).

Table S3: Virulence determinants and boundary elements of the extended T3SS region across the 12 *Providencia* isolates.

## FUNDING

This study was not funded by any grant.

## DATA AVAILABILITY

All data can be accessed via the information provided in the manuscript.

## ETHICS APPROVAL

Not relevant.

## ACKNOWLEDGMENTS

None.

## Notes

### Competing Interest Statement

The authors have declared no competing interest.

## REFERENCES

1. Ferrareso J, Lawton B, Bayliss S, Sheppard S, Cardazzo B, et al. Determining the prevalence, identity and possible origin of bacterial pathogens in soil. Environmental Microbiol 2020; 22:5327–5340. doi: 10.1111/1462-2920.15243.

2. Gessew GT, Desta AF, Adamu E. High burden of multidrug resistant bacteria detected in Little Akaki River. Comp Immunol, Microbiol Infect Dis 2022; 80:101723. doi: 10.1016/j.cimid.2021.101723.

3. Paiva MC, Reis MP, Costa PS, Dias MF, Bleicher L, et al. Identification of new bacteria harboring qnrS and aac(6’)-Ib/cr and mutations possibly involved in fluoroquinolone resistance in raw sewage and activated sludge samples from a full-scale WWTP. Water Res 2017; 110:27–37. doi: 10.1016/j.watres.2016.11.056.

4. Galac MR, Lazzaro BP. Comparative pathology of bacteria in the genus *Providencia* to a natural host, *Drosophila melanogaster*. Microbes Infect 2011; 13: 673–683. doi: 10.1016/j.micinf.2011.02.005.

5. Baker JL, Hendrickson EL, Tang X, Lux R, He X, et al. *Klebsiella* and *Providencia* emerge as lone survivors following long-term starvation of oral microbiota. Proc Natl Acad Sci U S A 2019; 116:8499–8504. doi: 10.1073/pnas.1820594116.

6. Zambruni M, Ochoa TJ, Somasunderam A, Cabada MM, Morales ML, et al. Stunting is preceded by intestinal mucosal damage and microbiome changes and is associated with systemic inflammation in a cohort of Peruvian infants. Am J Trop Med Hyg 2019; 101:1009–1017. doi: 10.4269/ajtmh.18-0975.

7. Chander Y, Goyal SM, Gupta SC. Antimicrobial resistance of *Providencia* spp. isolated from animal manure. Veterinary J 2006; 172: 188–191. doi: 10.1016/j.tvjl.2005.01.004.

8. O’Hara CM, Brenner FW, Miller JM. Classification, identification, and clinical significance of *Proteus*, *Providencia*, and *Morganella*. Clin Microbiol Rev 2000; 13: 534–546. doi: 10.1128/CMR.13.4.534.

9. Haynes J, Hawkey PM. *Providencia alcalifaciens* and travellers’ diarrhoea. Brit Med J 1989; 299:94–95. doi: 10.1136/bmj.299.6691.94-a.

10. Yoh M, Matsuyama J, Ohnishi M, Takagi K, Miyagi H, et al. Importance of *Providencia* species as a major cause of travellers’ diarrhoea. J Med Microbiol 2005; 54: 1077–1082. doi: 10.1099/jmm.0.45846-0.

11. Albert MJ, Alam K, Ansaruzzaman M, Islam MM, Rahman ASM, et al. Pathogenesis of *Providencia alcalifaciens*-induced diarrhea. Infect Immun 1992; 60: 5017–5024. doi: 10.1128/iai.60.12.5017-5024.1992.

12. Murata T, Iida T, Shiomi Y, Tagomori K, Akeda Y, et al. A large outbreak of foodborne infection attributed to *Providencia alcalifaciens*. J Infect Dis 2001; 184: 1050–1055. doi: 10.1086/323458.

13. Jorgensen HJ, Valheim M, Sekse C, Bergsjo BA, Wisloff H, et al. An official outbreak investigation of acute haemorrhagic diarrhoea in dogs in Norway points to *Providencia alcalifaciens* as a likely cause. Animals (Basel) 2021; 11: 3201. doi: 10.3390/ani11113201.

14. Albert MJ, Faruque ASG, Mahalanabis D. Association of *Providencia alcalifaciens* with diarrhea in children. J Clin Microbiol 1998; 36:1433–1435. doi: 10.1128/JCM.36.5.1433-1435.1998.

15. Bulach D, Carter GP, Albert MJ. Enteropathogenic *Providencia alcalifaciens*: A subgroup of *P. alcalifaciens* that causes diarrhea. Microorganisms 2024; 12: 1479. doi: 10.3390/microorganisms12071479.

16. Albert MJ, Ansaruzzaman M, Bhuiyan NA, Neogi PK, Faruque AS. Characteristics of invasion of Hep-2 cells by *Providencia alcalifaciens*. J Med Microbiol 1995; 42: 186–190. doi: 10.1099/00222615-42-3-186.

17. Klein JA, Predeus AV, Greissl AR, Clark-Herrera MM, Cruz E, et al. Pathogenic diversification of the gut commensal *Providencia alcalifaciens* via acquisition of a second type III secretion system. Infect Immun 2024; 92: e0031424. doi: 10.1128/iai.00314-24.

18. Hassan J, Matsuda S, Ishii E, Uda T, Motooka D, et al. A plasmid-encoded T3SS underlies the virulence of enteropathogenic *Providencia alcalifaciens* strains isolated from a large foodborne outbreak in Japan. Infect Immun 2026; 94: e0015126. doi: 10.1128/iai.00151-26.

19. Soltvedt EM, Lagesen K, Norstebo SF, Rodriguez-Campos S, Bergsjo B, et al. Canine *Providencia alcalifaciens*: virulence factors and phylogenetic analysis of an emerging enteropathogen. Microb Genom 2026; 12: 001628. doi: 10.1099/mgen.0.001628.

20. Blankenberg D, Gordon A, Von Kuster G, Coraor N, Taylor J, et al. Manipulation of FASTQ data with Galaxy. Bioinformatics 2010; 26: 1783–1785. doi: 10.1093/bioinformatics/btq281.

21. Katoh K, Standley DM. MAFFT multiple sequence alignment software version 7: improvements in performance and usability. Mol Biol Evol 2013; 30: 772–780. doi: 10.1093/molbev/mst010.

22. Minh BQ, Schmidt HA, Chernomor O, Schrempf D, Woodhams MD, et al. IQ-TREE 2: New models and efficient methods for phylogenetic inference in the genomic era. Mol Biol Evol 2020; 37: 1530–1534. doi: 10.1093/molbev/msaa015.

23. Kalyaanamoorthy S, Minh BQ, Wong TKF, von Haeseler A, Jermiin LS. ModelFinder: fast model selection for accurate phylogenetic estimates. Nat Methods 2017; 14: 587–589. doi: 10.1038/nmeth.4285.

24. Hoang DT, Chernomor O, van Haeseler A, Minh BQ, Vinh LS. UFBoot2: Improving the ultrafast bootstrap approximation. Mol Biol Evol 2018; 35: 518–522. doi: 10.1093/molbev/msx281

25. Vaughan TG. IcyTree: rapid browser-based visualization for phylogenetic trees and networks. Bioinformatics 2017; 33: 2392–2394. doi: 10.1093/bioinformatics/btx155.

26. Marchler-Bauer A, Derbyshire MK, Gonzales NR, Lu S, Chitsaz F, et al. CDD: NCBI’s conserved domain database. Nucleic Acids Res 2015; 43: D222–D226. doi: 10.1093/nar/gku1221.

27. Wagner S, Diepold A. A unified nomenclature for injectisome – Type III secretion systems. Curr Top Microbiol Immunol 2020; 427:1–10. doi: 10.1007/82_2020_210.

28. Hassan J, Hinenoya A, Hatanaka N, Awasthi SP, Manjunath GB, et al. A plasmid-mediated secretion system associated with invasiveness and diarrheagenicity of *Providencia rustigianii*. mBio 2024; 15: e0229724. doi: 10.1128/mbio.02297-24.

29. Galan JE, Lara-Tejero M, Marlovits TC, Wagner S. Bacterial type III secretion systems: specialized nanomachines for protein delivery into target cells. Annu Rev Microbiol 2014; 68: 415–438. doi: 10.1146/annurev-micro-092412-155725.

30. Cornelis GR. The type III secretion injectisome. Nat Rev Microbiol 2006; 4: 811–825. doi: 10.1038/nrmicro1526.

31. Klein JA, Dave BM, Raphenya AR, McArthur AG, Knodler LA. Functional relatedness in the Inv/Mxi-Spa type III secretion system family. Mol Microbiol 2017; 103:1010–1022. doi: 10.1111/mmi.13602.

32. Lawrence JG, Ochman H. Amelioration of bacterial genomes: rates of change and estimation of time of horizontal gene transfer. J Mol Evol 1997; 44: 383–397. doi: 10.1007/pl00006158.

33. Hacker J, Kaper JB. Pathogenicity islands and the evolution of microbes. Annu Rev Microbiol 2000; 54:641–679. doi: 10.1146/annurev.micro.54.1.641.

34. Rocha EPC, Danchin A. Base composition bias might result from competition for metabolic resources. Trends Genet 2002; 18:291–294. doi: 10.1016/S0168-9525(02)02690-2.

35. Dobrindt U, Hochhut B, Hentschel U, Hacker J. Genomic islands in pathogenic and environmental microorganisms. Nat Rev Microbiol 2004; 2:414–424. doi: 10.1038/nrmicro884.

36. Toussaint A, Merlin C. Mobile elements as a combination of functional modules. Plasmid 2002; 47:26–35. doi: 10.1006/plas.2001.1552.

37. McDaniel TK, Jarvis KG, Donnenberg MS, Kaper JB. A genetic locus of enterocyte effacement conserved among diverse enterobacterial pathogens. Proc Natl Acad Sci USA 1995; 92: 1664–1668. doi: 10.1073/pnas.92.5.1664.

38. Mills DM, Bajaj V, Lee CA. A 40 kb chromosomal fragment encoding *Salmonella typhimurium* invasion genes is absent from the corresponding region of the *Escherichia coli* K-12 chromosome. Mol Microbiol 1995; 15: 749–759. doi: 10.1111/j.1365-2958.1995.tb02382.x.

39. Hacker J, Blum-Oehler G, Muhldorfer I, Tschape H. Pathogenicity islands of virulent bacteria: structure, function and impact on microbial evolution. Mol Microbiol 1997; 23: 1089–1097. doi: 10.1046/j.1365-2958.1997.3101672.x.

40. Schmidt H, Hensel M. Pathogenicity islands in bacterial pathogens. Clin Microbiol Rev 2004; 17: 14–56. doi: 10.1128/CMR.17.1.14-56.2004.

41. Buchrieser C, Glaser P, Rusniok C, Nedjari H, D’Hauteville H, et al. The virulence plasmid pWR100 and the presence of proteins secreted by the type III secretion apparatus of *Shigella flexneri*. Mol Microbiol 2000; 38: 760–771. doi: 10.1046/j.1365-2958.2000.02179.x.

42. Venkatesan MM, Goldberg MB, Rose DJ, Grotbeck EJ, Burland V, et al. Complete DNA sequence and analysis of the large virulence plasmid of *Shigella flexneri*. Infect Immun 2001; 69: 3271–3285. doi: 10.1128/IAI.69.5.3271-3285.2001.

43. Galan JE, Curtiss R III. Cloning and molecular characterization of genes whose products allow *Salmonella typhimurium* to penetrate tissue culture cells. Proc Natl Acad Sci USA 1989; 86: 6383–6387. doi: 10.1073/pnas.86.16.6383.

44. Cornelis GR, Biot T, Lambert de Rouvroit C, Michiels T, Mulder B, et al. The *Yersinia* yop regulon. Mol Microbiol 1989; 3: 1455–1459. doi: 10.1111/j.1365-2958.1989.tb00129.x.

