## Supplementary material for "Comparative Genomics of the Core Type III Secretion System Locus, Extended T3SS Region, and Pathogenicity Islands in Enteropathogenic *Providencia alcalifaciens* and *P. rustigianii*": Prov_T3SS_TableS3

**Table S3. Virulence determinants and boundary elements of the extended T3SS region across the 12 *Providencia* isolates.**

| Isolate identity* | Accession number | Flanking virulence determinants | Left boundary element | Right boundary element |
| --- | --- | --- | --- | --- |
| 2939/90 | NZ_CP116944.1 | CIF, WxxxE, BopA, EspG, OspG, ADPRT | IS1 family transposase | RepA family replication protein |
| 205/92 | CP151777.1 | BopA, EspG, ADPRT, TcdA/TcdB | Hypothetical protein | RepA family replication protein |
| RIMD1656011 | NZ_AP051992.1 | CIF, WxxxE, BopA, EspG, TcdA/TcdB, ADPRT, OspG | Transposase family protein | RepA family replication protein |
| RIMD1656030 | NZ_AP051995.1 | CIF, OspG, ADPRT | Transposase family protein | RepA family replication protein |
| 2019-04-29292-1-3 | NZ_OU659163.1 | CIF, WxxxE, BopA, EspG, PTP, NEL-E3 | Type II secretion system pilot lipoprotein GspS | DUF3491 domain-containing protein |
| 2019-04-28369-1-2 | NZ_OU659121.1 | CIF, WxxxE, BopA, EspG, PTP, NEL-E3 | IS3 family transposase | Type II secretion system pilot lipoprotein GspS |
| 2019-04-29034-1-3 | NZ_OU659126.1 | CIF, WxxxE, BopA, EspG, PTP, NEL-E3 | IS3 family transposase | Type II secretion system pilot lipoprotein GspS |
| 2019-04-27799-1-2 | NZ_OU659114.1 | WxxxE, BopA, EspG, PTP, NEL-E3 | IS3 family transposase | Type II secretion system pilot lipoprotein GspS |
| 2019-04-28370-1-5 | NZ_OU659132.1 | WxxxE, BopA, EspG, PTP, NEL-E3 | IS3 family transposase | Type II secretion system pilot lipoprotein GspS |
| 2019-01-3283-1-1 | NZ_OU659119.1 | OspG, CIF, AT | IS3 family transposase | IS3 family transposase |
| 2019-04-29290-1-7 | NZ_OU659151.1 | NEL-E3, OspG, CIF | Integrase core domain-containing protein | Transposase |
| *P. rustigianii* JH-1 | NZ_AP018947.1 | CIF, OspG | IS481 family transposase | Integrase core domain-containing protein |

Footnotes: *Unless otherwise noted, strains belong to *Providencia alcalifaciens.* CIF, cycle-inhibiting factor; WxxxE, WxxxE-family effector; BopA, BopA-family entry factor; EspG, EspG-domain protein; PTP, protein-tyrosine phosphatase; NEL-E3, NEL-type E3 ubiquitin ligase; ADPRT, ADP-ribosyltransferase; TcdA/TcdB, catalytic glycosyltransferase toxin; OspG, OspG family effector kinase; AT, acetyltransferase.
